# Single-cell transcriptomic profiling of the developing human cortex in 22q11.2 deletion syndrome

**DOI:** 10.64898/2026.12.11.772975

**Authors:** Dhriti Nagar, Zunsong Hu, Li Li, Zhaohui Gu, Anca M. Hrastinski

## Abstract

22q11.2 deletion syndrome (22q11.2DS) is the most diagnosed human microdeletion and the single strongest genetic risk factor for schizophrenia, yet the cellular and molecular changes that predispose the developing human brain to neuropsychiatric diseases remain poorly defined. Here we present a single-cell RNA-sequencing (scRNA-seq) resource of human fetal cortical tissue at 15 weeks and 6 days post-conception (15w6d PCW) from an individual with 22q11.2DS and a gestational-age-matched control, profiled directly (0 h) and after short-term *ex vivo* culture (24 h). Across 52,548 quality-controlled singlets (58,401 raw droplet-captured cells), we identify nine major neural and non-neural populations and map the transcriptional consequences of the deletion at single-cell resolution. Cell-type-specific differential expression and gene-set enrichment analyses reveal dysregulation of mitochondrial and metabolic programs alongside neurodevelopmental and synaptic pathways, and pseudotime and RNA-velocity analyses indicate altered maturation dynamics of the excitatory-neuron lineage. Differentially expressed genes converge significantly on curated risk genes for schizophrenia, major depressive disorder, bipolar disorder, and Alzheimer’s disease. This exclusive database provides the first in-depth, cell-type-specific transcriptional map of a developing primary cortical tissue from 22q11.2DS compared to control. This novel knowledge serves as a key, long-awaited resource for the scientific community studying 22q11.2DS and other neuropsychiatric diseases, and has direct application to mechanistic discovery, drug development, and preclinical model selection for future studies targeting human-relevant discovery. Separately, it provides strong support for early, cell-type-specific mitochondrial and metabolic vulnerability as a convergent mechanism predisposing the developing 22q11.2DS brain to neuropsychiatric diseases.

## Introduction

22q11.2 deletion syndrome (22q11.2DS) results from the hemizygous deletion on chromosome 22 (typically spanning low-copy repeats LCR22A–D) and is the most commonly identified microdeletion in humans, occurring in roughly 1 in 2,000 to 4,000 live births^1,2^. Its clinical spectrum includes congenital cardiac, craniofacial, and immune phenotypes, but its neuropsychiatric burden is particularly important for life-long quality of life. Specifically, it confers up to a ∼25-fold increased risk of schizophrenia and higher rates of autism spectrum disorder, attention-deficit/hyperactivity disorder (ADHD), intellectual disability, anxiety, and mood disorders^3–7^. This makes 22q11.2DS a uniquely tractable genetic model for understanding how a specific molecular lesion leads to complex neuropsychiatric phenotypes. Despite this, the developmental cellular and molecular foundations of brain injury in 22q11.2DS remain only partly understood. Most knowledge comes from mouse models, induced pluripotent stem cell (iPSC)-derived neurons, and more recently, brain organoids and assembloids, including work from our laboratory. These systems have proposed disrupted neuronal maturation, impaired interneuron migration, synaptic deficits, and mitochondrial and metabolic abnormalities^6,8–16^. However, comprehensive analyses of the primary human brain tissue have been lacking due to lack of access to functional human brain tissue, a major gap that has so far prevented the validation of existing biological knowledge from preclinical models directly in primary human tissue to establish relevance, and has left the field without a complete molecular map of the human disorder.

Here, we generate the first single-cell transcriptomic dataset of human fetal cortical tissue from a male individual with 22q11.2DS and a gestational-age- and sex-matched control at 15w6d PCW, collected on the same day and processed in parallel. We provide this to the neuroscience field as an analytical resource, with three aims: (i) to catalog cell-type composition and the cell-type-specific transcriptional footprint of the deletion; (ii) to identify common and divergent dysregulated molecular pathways within each cell type, as well as altered developmental trajectories; and (iii) to use these data to conceive future experimental hypotheses in preclinical models, with emphasis on mitochondrial dysfunction as a likely convergent mechanism of developmental brain injury and increased risk for neuropsychiatric disorders in 22q11.2DS.

## Results

### A single-cell atlas of the human fetal brain in 22q11.2DS

We profiled human fetal cortical tissue at 15w6d PCW from a 22q11.2DS donor and a gestational-age-matched control using droplet-based scRNA-seq (Figure 1a). Each sample was processed at two time points: immediately upon collection (0 h), and after 24 h of *ex vivo* slice culture (see below), yielding four libraries. Cell Ranger alignment recovered 58,401 droplets prior to filtering (control 0 h: 18,316 cells; 22q11.2DS 0 h: 18,166 cells; control 24 h: 7,831 cells; 22q11.2DS 24 h: 14,088 cells; >31,200 genes detected per sample; median 2,868–3,143 genes per cell at 0 h; Table 2; **Figure S1c,d**). Following stringent quality-control filtering and doublet removal, 52,548 high-confidence singlets were retained across the four libraries (control 0 h: 16,504; 22q11.2DS 0 h: 16,455; control 24 h: 7,025; 22q11.2DS 24 h: 12,564).

**Figure 1.**
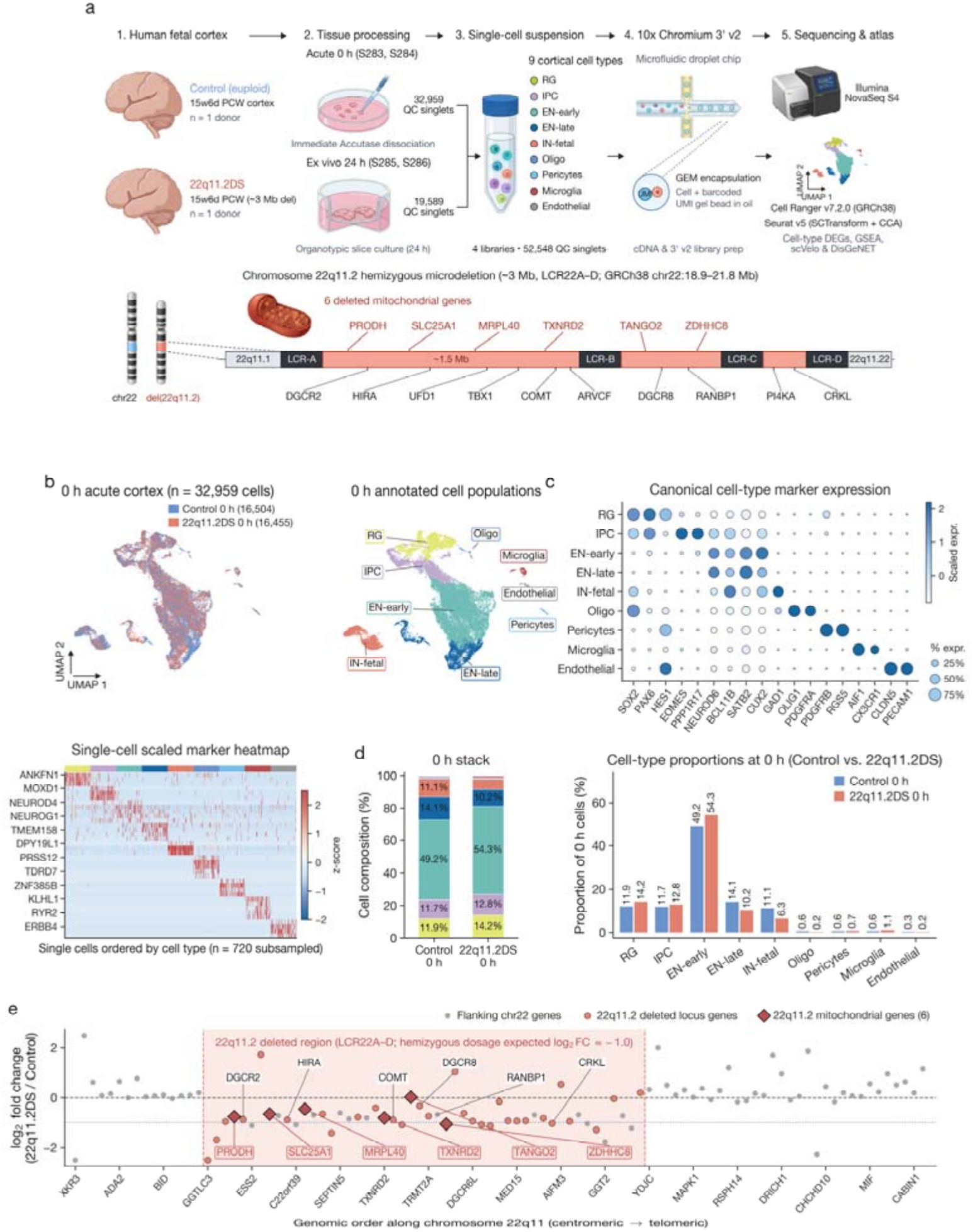
Single-cell transcriptomic atlas of the 15w6d PCW 22q11.2DS human fetal telencephalon at 0 h. **(a)** Experimental workflow for matched 0 h acute dissociation and 24 h *ex vivo* cortical slice culture scRNA-seq (left) and schematic of the chromosome 22q11.2 LCR22A–D hemizygous deletion highlighting the six deleted mitochondrial genes (*MRPL40, PRODH, SLC25A1, TANGO2, TXNRD2, ZDHHC8*; right). **(b)** Integrated UMAP embedding of 0 h quality-controlled singlets (*n* = 32,959 cells) colored by genotype (Control 0 h vs. 22q11.2DS 0 h; left) and by the nine annotated neural and non-neural cell types (right). **(c)** Dot plot of canonical cell-type markers (top) and single-cell scaled expression heatmap of top cluster-defining coding markers across all nine populations (bottom). **(d)** Cell-type composition at 0 h shown as stacked percentages (left) and direct grouped percentage comparisons between Control 0 h and 22q11.2DS 0 h (right). **(e)** Regional differential expression profile (log□ fold change, 22q11.2DS vs. Control) ordered by genomic coordinate across chromosome 22q11.2, contrasting deleted LCR22A–D locus genes (including the six highlighted mitochondrial genes) against flanking disomic genes.

Unsupervised clustering followed by reference-guided and canonical marker-based annotation resolved nine major populations: radial glia (RG), intermediate progenitor cells (IPC), early and late fetal excitatory neurons (EN-fetal-early, EN-fetal-late), fetal inhibitory interneurons (IN-fetal), oligodendrocyte-lineage cells (OPC/Oligo), pericytes, microglia, and endothelial cells (Figure 1b). Canonical and top cluster markers cleanly distinguished each population at both population and single-cell levels (Figure 1c; **Figure S1a**). Comparing the genotype-matched 0 h samples, cell-type proportions differed between 22q11.2DS and control, with an enrichment of early excitatory neurons, progenitors, and microglia alongside relative reductions in late excitatory neurons, inhibitory interneurons, and oligodendrocyte-lineage cells in 22q11.2DS (Figure 1d). Across chromosome 22q11.2, genes mapping inside the deleted LCR22A–D interval exhibited a sharp, region-specific ∼50% dosage reduction (log□ fold change ≈ −0.6 to −1.1) relative to flanking disomic intervals, including consistent reductions across the four broadly expressed mitochondrial locus genes (*SLC25A1*, *MRPL40*, *TXNRD2*, and *ZDHHC8*), whereas *TANGO2* showed modest, cell-type-restricted reduction and *PRODH* was sparsely detected primarily in pericytes (Figure 1e; **Figure S1b**).

### Short-term ex vivo culture preserves composition and reveals accelerated progenitor differentiation

Because human fetal brain tissue is scarce and downstream functional perturbation experiments require viable *ex vivo* slice culture, we assessed whether short-term (24 h) culture preserves cellular diversity. Comparing matched 0 h and 24 h samples, the full complement of nine cell populations was retained after 24 h in both genotypes (Figure 2a,b). However, cell-type proportions shifted systematically between time points, characterized by a decline in cycling/neurogenic progenitors (RG and IPC) and concomitant expansion of post-mitotic excitatory neuronal fractions, consistent with ongoing neurogenesis and differentiation during culture (Figure 2c,d). Notably, progenitor depletion and early neuronal accumulation were accentuated in the 22q11.2DS background (Figure 2c,d), consistent with a tendency toward premature progenitor differentiation. Together, these data establish that 24 h *ex vivo* culture broadly preserves the fetal cortical cellular landscape, supporting the dataset’s utility as a reference for *ex vivo* modeling while documenting the maturation shift induced by culture.

**Figure 2.**
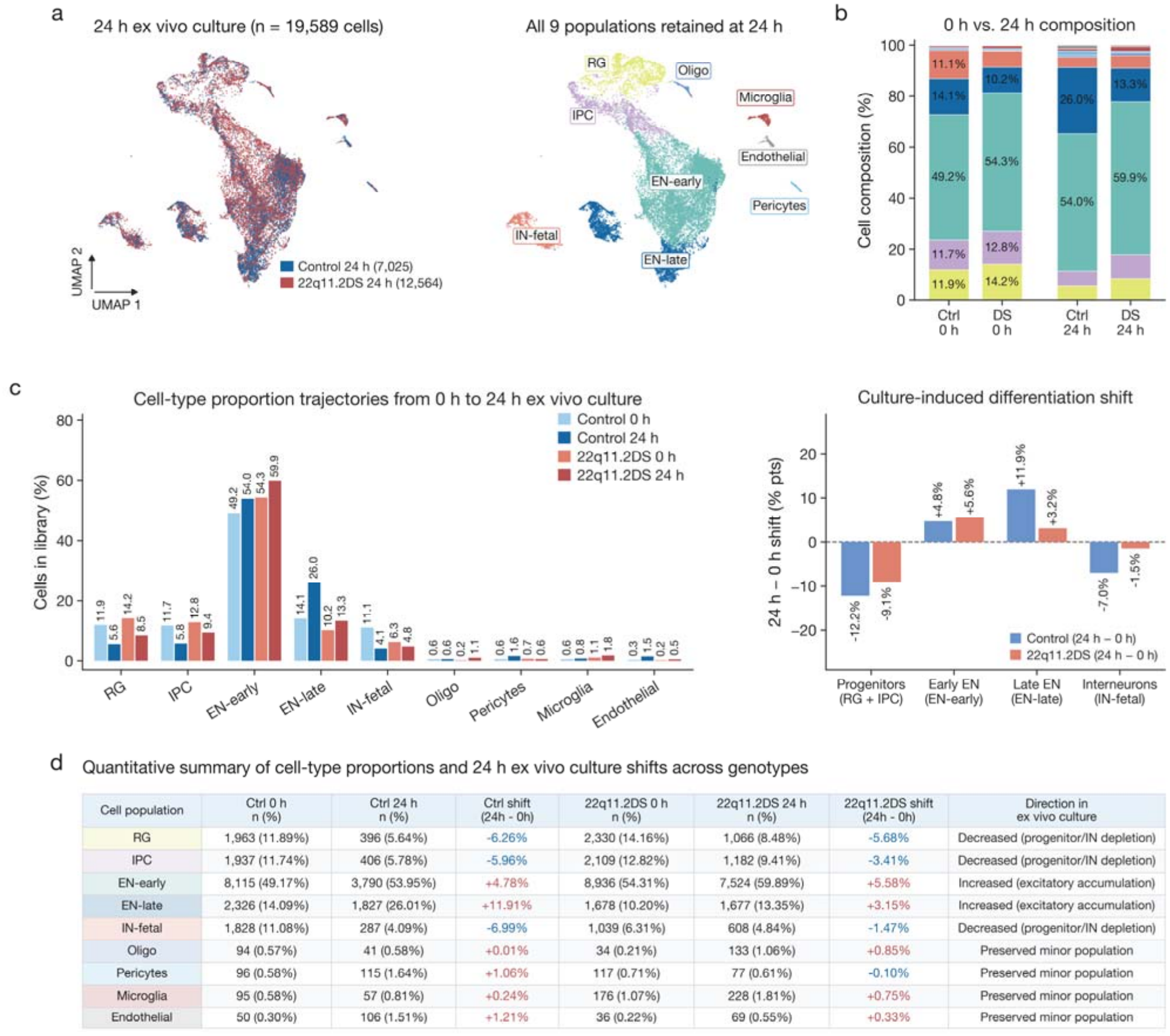
Short-term 24 h *ex vivo* slice culture preserves cellular diversity and reveals accelerated progenitor differentiation. **(a)** Integrated UMAP embeddings of 24 h singlets (*n* = 19,589 cells) colored by genotype (Control 24 h vs. 22q11.2DS 24 h; left) and by the nine annotated cell types (right). **(b)** Cell-type composition at 24 h shown as stacked proportions (left) and grouped percentage bars comparing Control 24 h versus 22q11.2DS 24 h (right). **(c)** Quantitative comparison of cell-type proportions across all four conditions (Control 0 h, Control 24 h, 22q11.2DS 0 h, and 22q11.2DS 24 h), illustrating culture-associated progenitor (RG/IPC) depletion and post-mitotic neuronal shifts. **(d)** Summary table detailing post-QC cell counts, relative percentages, percentage-point (□%) changes, and 24 h / 0 h fold ratios across all nine populations in Control and 22q11.2DS.

### Cell-type-specific differential gene expression across the transcriptome

Beyond the deleted locus itself, genome-wide differential expression analysis (22q11.2DS versus control within each population; Wilcoxon rank-sum test, Benjamini–Hochberg FDR < 0.05, |log□ FC| > 0.25) identified 7,338 unique differentially expressed genes (DEGs) across the atlas, with marked variation in magnitude and direction across cell types (Figure 3a). The largest transcriptional perturbations occurred in early fetal excitatory neurons (EN-fetal-early: 3,636 DEGs; 604 up, 3,032 down), intermediate progenitors (IPC: 3,482 DEGs; 395 up, 3,087 down), radial glia (RG: 2,902 DEGs; 298 up, 2,604 down), late fetal excitatory neurons (EN-fetal-late: 2,567 DEGs; 789 up, 1,778 down), and fetal cortical interneurons (IN-fetal: 1,530 DEGs; 322 up, 1,208 down), compared with glial and vascular compartments (oligodendrocytes: 439; pericytes: 74; microglia: 59; endothelial: 12; Figure 3a–j). Per-cell-type volcano plots confirmed consistent downregulation of 22q11.2 hemizygous locus genes alongside distinct, lineage-specific *trans*-acting transcriptional responses (Figure 3b–j), underscoring selective vulnerability of developing excitatory and inhibitory neural lineages.

**Figure 3.**
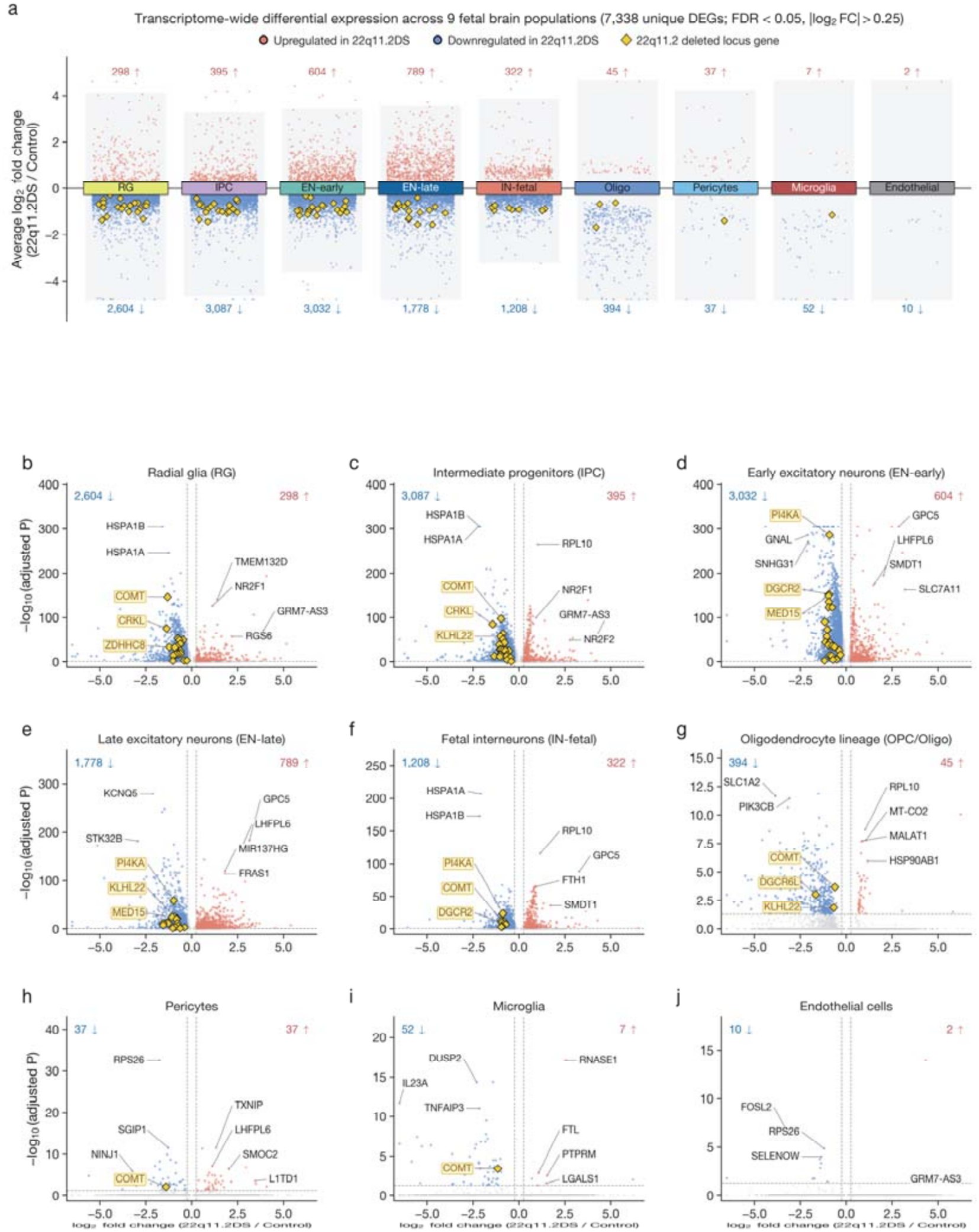
Cell-type-resolved whole-transcriptome differential gene expression in 22q11.2DS versus Control. **(a)** Multi-cluster differential expression summary strip across all nine fetal cortical populations (FDR < 0.05, |log□ FC| > 0.25), displaying upregulated (coral) and downregulated (navy) transcriptome-wide DEGs, overlaid 22q11.2 locus DEGs (gold diamonds), and exact up/down gene counts per cluster. **(b–j)** Individual whole-transcriptome volcano plots (−log□□(*P*_adj) vs. log□ fold change) for **(b)** RG, **(c)** IPC, **(d)** EN-fetal-early, **(e)** EN-fetal-late, **(f)** IN-fetal, **(g)** Oligodendrocytes, **(h)** Pericytes, **(i)** Microglia, and **(j)** Endothelial cells, highlighting 22q11.2 deletion genes and top DEGs.

### Hemizygous loss of 22q11.2 locus genes and convergent pathway dysregulation across cell types

As expected for a hemizygous microdeletion, genes within the 22q11.2 locus were broadly reduced in 22q11.2DS cells compared to controls across the dataset (Figure 4a,b). Downregulated locus genes ordered from LCR22A to LCR22D included *DGCR2*, *ESS2*, *RANBP1*, *HIRA*, *CLTCL1*, *UFD1*, *CDC45*, *SEPTIN5*, *COMT*, *DGCR8*, *MED15*, *PI4KA*, *CRKL*, and *LZTR1*, as well as the four broadly expressed 22q11.2 mitochondrial genes *SLC25A1*, *MRPL40*, *TXNRD2*, and *ZDHHC8* (whereas *TANGO2* reached FDR-significant reduction only in IPC and *PRODH* was sparsely detected primarily in pericytes). Resolving locus expression alongside each cluster’s spatial UMAP distribution (Figure 4a,b), the regional haploinsufficient decrease across the LCR22A–D interval relative to disomic centromeric and telomeric flanking genes was most pronounced in neural progenitor and neuronal clusters, including *EN-early* (32/34 tested 22q11.2 genes significantly downregulated), *RG* (30/37), *IPC* (29/37), *EN-late* (23/37), and *IN-fetal* (12/31), while sparser non-neuronal populations showed consistent negative dosage trends with fewer genes reaching transcriptome-wide FDR significance (*Oligodendrocytes* 4/37, *Microglia* 2/37, *Pericytes* 1/36, *Endothelial* 0/37).

**Figure 4.**
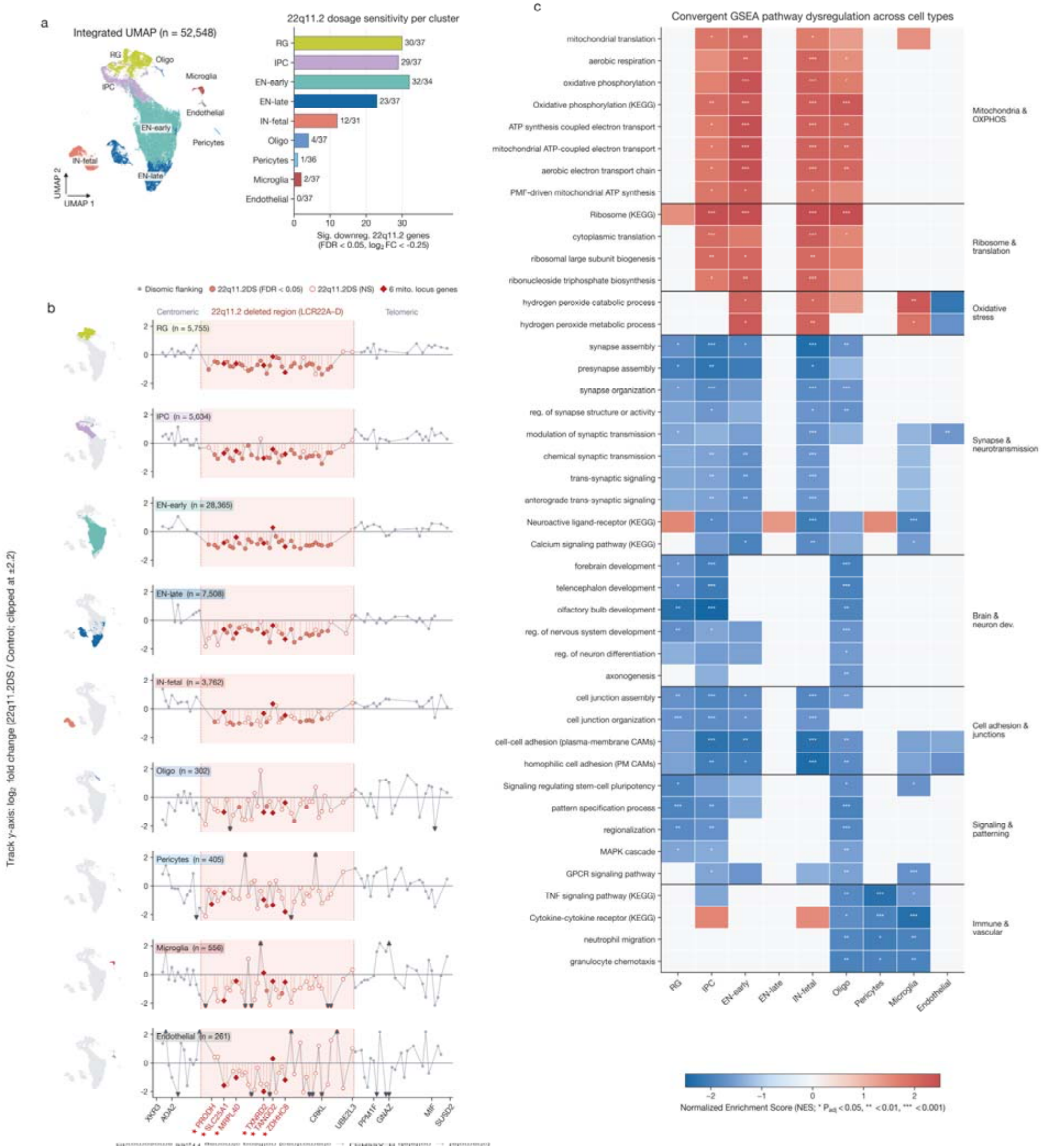
Cell-type-resolved 22q11.2 locus haploinsufficiency and shared GSEA pathway dysregulation. **(a)** Integrated 4-library UMAP (*n* = 52,548 cells across nine fetal cortical populations) paired with per-cluster counts of significantly downregulated 22q11.2 deleted-region genes (FDR < 0.05, log□FC < −0.25). **(b)** Nine stacked cell-type-resolved tracks pairing each cluster’s highlighted UMAP silhouette (left) with its genomic-ordered chromosome 22q11 regional log□ fold-change profile (22q11.2DS vs. Control) spanning centromeric disomic flanking genes, the shaded LCR22A–D deletion interval, and telomeric disomic flanking genes; crimson diamonds and red stars (⍰) denote the six mitochondrial locus genes. **(c)** Cross-cell-type Normalized Enrichment Score (NES) matrix of shared significantly dysregulated GO Biological Process and KEGG pathways (*P*_adj < 0.05), grouped by biological theme. Full per-cell-type GSEA results are shown in **Figures S2–S10.**

Gene-set enrichment analysis (GSEA) performed independently within each cell type revealed coordinated pathway dysregulation that converged across multiple populations (Figure 4c), with comprehensive per-cell-type GO (Cellular Component, Molecular Function, Biological Process) and KEGG split dot plots provided in **Figures S2–S10**. Recurrent cross-cell-type themes included pronounced activation of mitochondrial respiratory chain, oxidative phosphorylation, and ribosomal/translational programs alongside coordinated suppression of synaptic signaling, membrane potential regulation, and forebrain morphogenesis/neuronal differentiation programs, most prominently in IPC, EN-fetal-early, IN-fetal, and oligodendrocyte-lineage cells (Figure 4c; **Figures S2–S10**).

### Altered developmental trajectories of the excitatory-neuron lineage

To examine neurodevelopmental lineage dynamics, we reconstructed single-cell trajectories across the neural manifold using Slingshot principal curves and Monocle3 graph-autocorrelation testing (Figure 5). Cells organized along a coherent dorsal neurogenic trajectory progressing from radial glia through intermediate progenitors into early and late fetal excitatory neurons (RG → IPC → EN-fetal-early → EN-fetal-late), alongside a distinct inhibitory interneuron branch (Figure 5a,b). Orthogonal RNA-velocity stream embeddings (velocyto/scVelo) independently recovered directional transcriptional flow from cycling radial glia and IPCs into differentiating excitatory neurons (Figure 5c).

**Figure 5.**
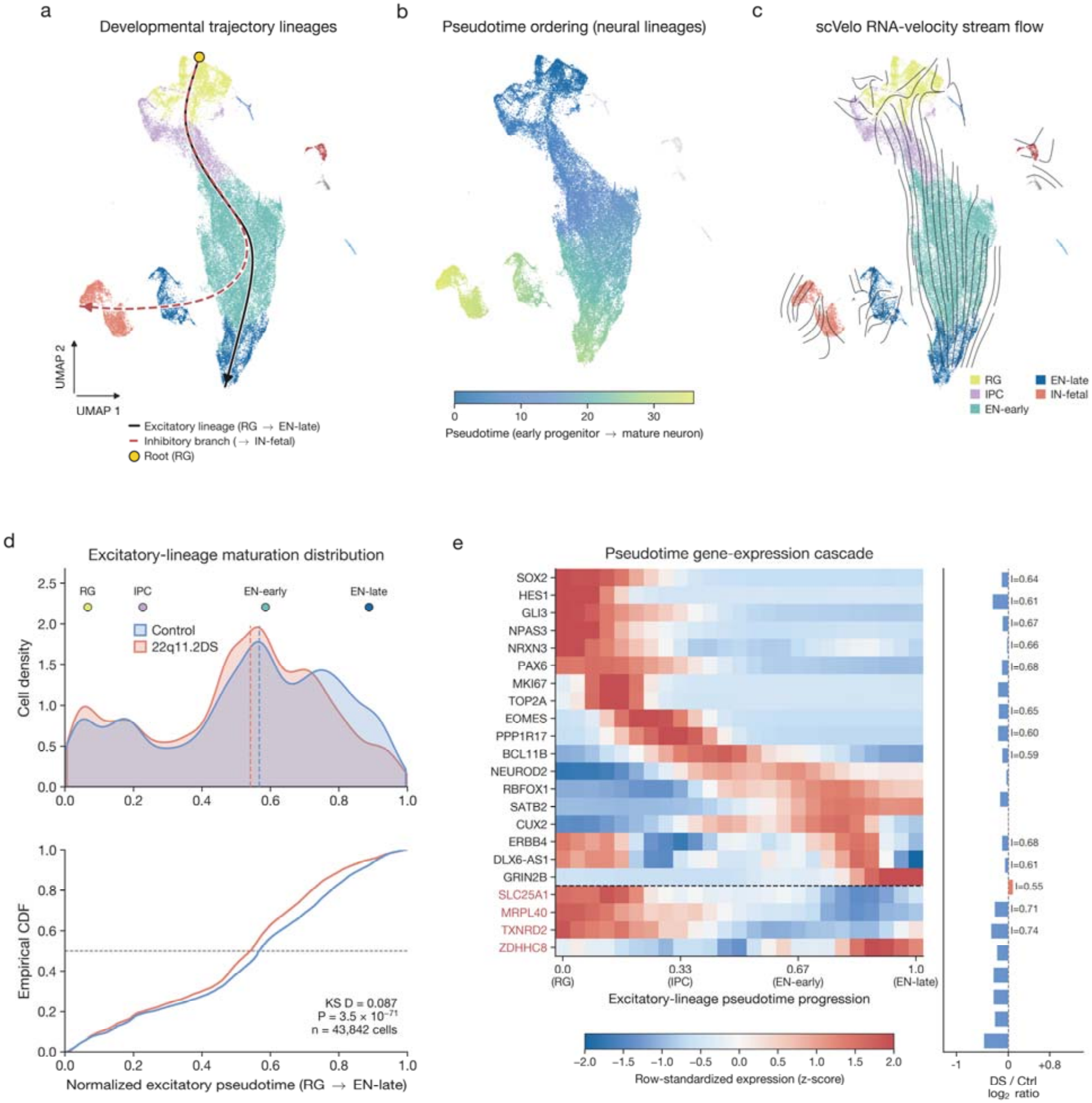
Pseudotime and RNA-velocity developmental trajectories reveal altered excitatory-lineage maturation dynamics in 22q11.2DS. **(a)** Neural UMAP embedding overlaid with Slingshot principal lineage curves resolving the dorsal excitatory maturation axis (RG → IPC → EN-early → EN-late) and the inhibitory interneuron branch. **(b)** Continuous normalized pseudotime projected onto the UMAP manifold. **(c)** Vector scVelo RNA-velocity stream trajectories superimposed on the unified nine-cell-type embedding, independently confirming directional progenitor-to-neuron differentiation flow. **(d)** Comparison of Control versus 22q11.2DS cell density (top; dashed vertical lines mark group medians) and empirical cumulative distribution functions (bottom; two-sample Kolmogorov–Smirnov *D* = 0.087, *P* = 3.5 × 10^−71^, *n* = 43,842 excitatory-lineage cells) along excitatory pseudotime. **(e)** Smoothed z-scored expression cascade of key neurodevelopmental genes along excitatory pseudotime (left) paired with their Monocle3 Moran’s I spatial autocorrelation statistics (right).

Projecting genotypes onto the excitatory-lineage pseudotime axis (*n* = 43,842 cells) revealed a highly significant redistribution of 22q11.2DS cells relative to control (two-sample Kolmogorov–Smirnov *D* = 0.087, *P* = 3.5 × 10^−71^; Figure 5d), marked by premature accumulation in the early post-mitotic excitatory window (EN-fetal-early) and relative depletion at terminal late excitatory maturation states (EN-fetal-late). Genes most strongly associated with pseudotime progression by Monocle3 Moran’s *I* spatial autocorrelation captured the canonical sequential wave from mitotic/radial glia regulators (*MKI67*, *TOP2A*, *SOX2*, *GLI3*, *HES1*, *PAX6*) through intermediate progenitor factors (*EOMES*) to synaptic and receptor genes (*NRXN3*, *ERBB4*, *NPAS3*, *DLX6-AS1*; Figure 5e).

### 22q11.2DS DEGs converge on neuropsychiatric and neurodegenerative disease genes

To connect fetal cell-level transcriptional dysregulation to clinical neuropsychiatric risk, we tested whether stringent global 22q11.2DS DEGs (784 genes at |log□ FC| > 1.0, FDR < 0.05) are enriched for curated DisGeNET disease-gene sets across six neuropsychiatric, neurodevelopmental, and neurodegenerative disorders (Table 1; Figure 6). 22q11.2DS DEGs overlapped significantly with risk-gene sets for schizophrenia (42/995 genes, two-sided Fisher’s exact test *P* = 0.0012), major depressive disorder (13/238, *P* = 0.0097), bipolar disorder (21/489, *P* = 0.018), and Alzheimer’s disease (11/209, *P* = 0.022), whereas overlaps with intellectual disability (21/1,143, *P* = 0.18) and autism spectrum disorder (12/543, *P* = 0.78) did not reach statistical significance (Table 1; Figure 6a–c). The strongest convergence, with schizophrenia, mirrors the clinical psychiatric outcome most strongly associated with 22q11.2DS, indicating that schizophrenia-linked molecular programs are already perturbed in mid-gestation human cortex. Cell-type-resolved Fisher’s exact odds-ratio profiling localized disease-gene enrichment to specific neural and vascular/glial compartments (Figure 6d), and examining the 42 schizophrenia-overlapping DEGs highlighted pleiotropic synaptic, signaling, and metabolic genes shared across mood and psychotic disorders (Figure 6e).

**Figure 6.**
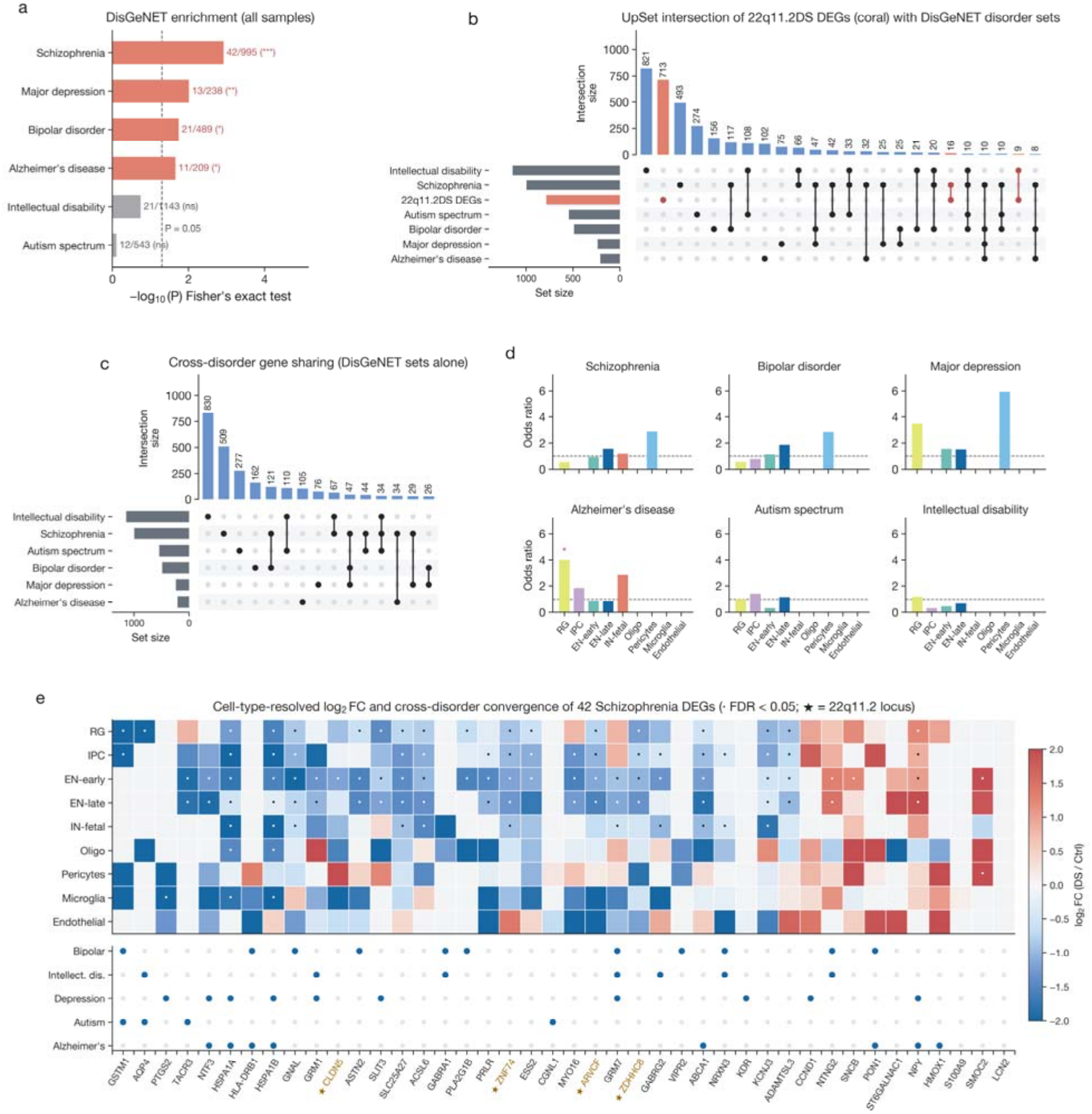
Convergence of 22q11.2DS differentially expressed genes on curated DisGeNET neuropsychiatric and neurodegenerative risk-gene sets. **(a)** Two-sided Fisher’s exact enrichment (−log□□(*P*)) of global 22q11.2DS DEGs across six DisGeNET disorder gene sets (dashed line, *P* = 0.05; labels report overlapping DEGs / total genes in set). **(b)** UpSet intersection plot of 22q11.2DS DEGs (*n* = 784) against the six DisGeNET disorder sets (coral bars highlight intersections containing 22q11.2DS DEGs). **(c)** UpSet intersection plot illustrating baseline pleiotropic gene sharing among the six curated DisGeNET disorder sets alone. **(d)** Cell-type-resolved Fisher’s exact Odds Ratio (OR) bar charts testing enrichment of per-cell-type DEGs across the six disorders (asterisks mark nominal/FDR significance). **(e)** Cell-type log□ fold-change profile (top) and binary cross-disorder membership matrix (bottom) for all 42 schizophrenia-convergent 22q11.2DS DEGs.

**Table 1.** Overlap of 22q11.2DS differentially expressed genes (22q11.2DS versus Control, all samples) with curated DisGeNET disease-gene sets. *P* values from two-sided Fisher’s exact testing.

| **Disorder** | **Genes in set** | **Overlapping DEGs** | **Significance** | **P value** |
|---|---|---|---|---|
| Schizophrenia | 995 | 42 | *** | 0.0012 |
| Major depressive disorder | 238 | 13 | ** | 0.0097 |
| Bipolar disorder | 489 | 21 | * | 0.018 |
| Alzheimer's disease | 209 | 11 | * | 0.022 |
| Intellectual disability | 1,143 | 21 | ns | 0.18 |
| Autism spectrum disorder | 543 | 12 | ns | 0.78 |

**Table 2.**
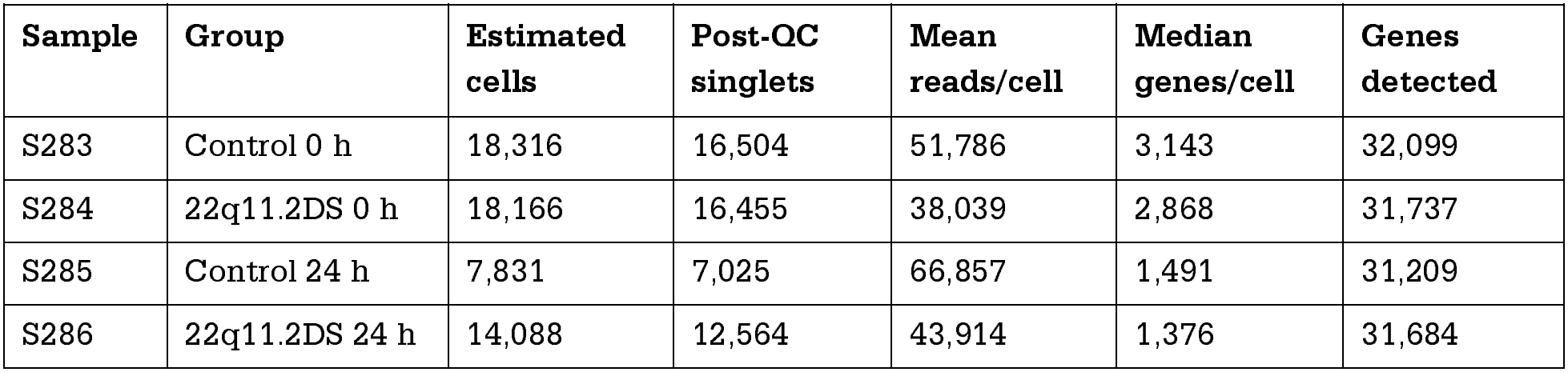
Per-library 10x Genomics Cell Ranger v7.2.0 single-cell quality-control metrics (pre-filtering droplet recovery; post-QC singlet counts are detailed in Figure 2d).

### Mitochondrial dysfunction as a driver of neuronal defects in 22q11.2DS

Integrating cell-type-specific differential expression and pathway enrichment revealed a coherent, multi-layered mitochondrial stress phenotype (Figure 7). Within the deleted 22q11.2 interval, *SLC25A1* (mitochondrial citrate transporter), *MRPL40* (mitoribosomal large subunit protein), *TXNRD2* (mitochondrial thioredoxin reductase), and *ZDHHC8* were significantly downregulated across three to five neural populations, directly linking hemizygous locus loss to primary bioenergetic and redox compromise (Figure 7b). Against this backdrop, mitochondrially encoded electron-transport-chain (mtDNA ETC) transcripts (*MT-ND1–6*, *MT-CYB*, *MT-CO1–3*, *MT-ATP6/8*) were paradoxically upregulated across eight of nine cell types (Figure 7a), and nuclear-encoded ETC Complex I–V subunits exhibited an ∼5:1 upregulation bias across neural populations, including strong Complex IV induction (Figure 7c), a hallmark transcriptional signature of compensatory mitochondrial stress.

**Figure 7.**
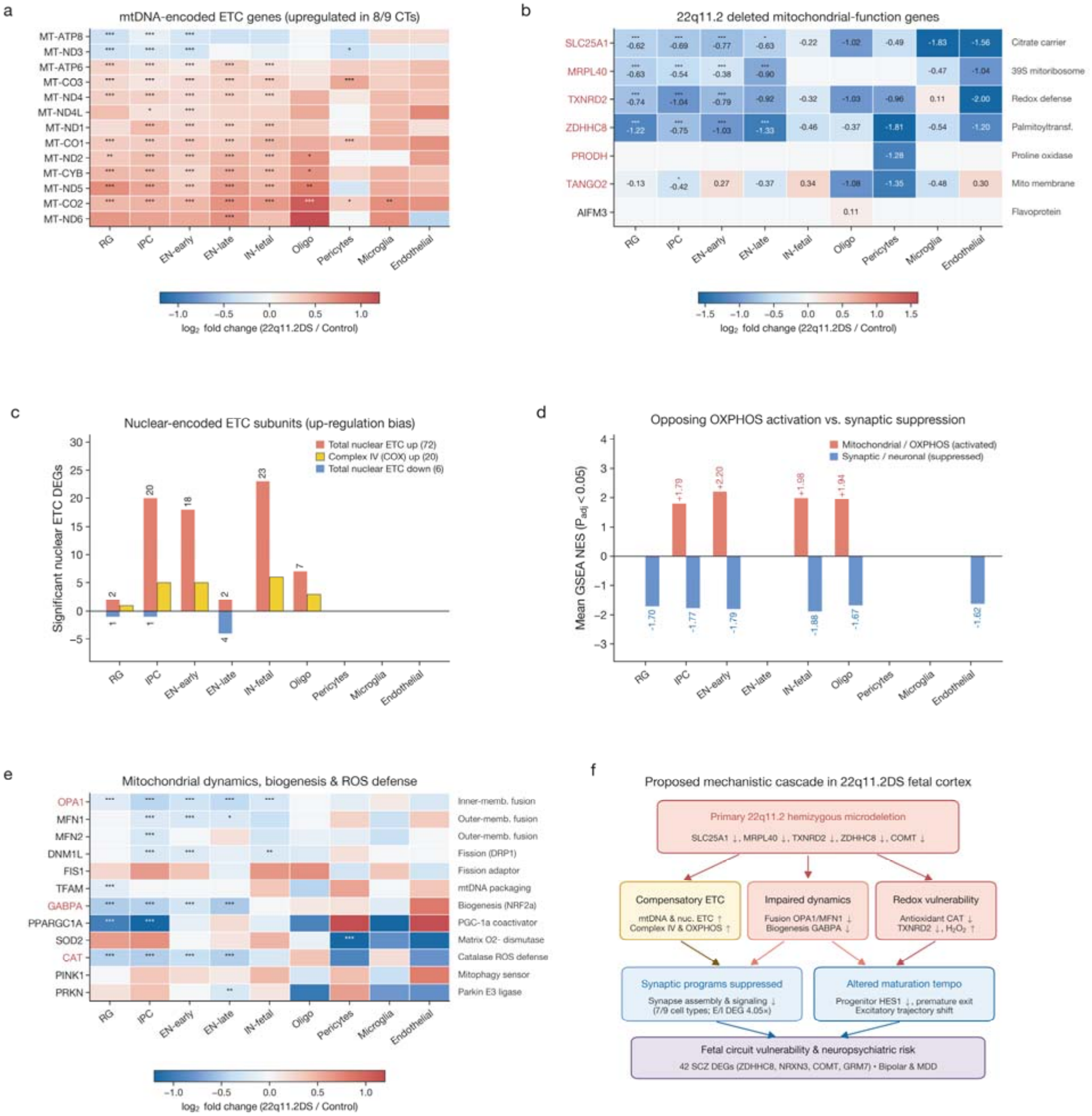
Mitochondrial haploinsufficiency, compensatory ETC induction, and impaired organelle quality control drive selective neuronal vulnerability in 22q11.2DS. **(a)** Cell-type log□ fold-change heatmap of the 13 mitochondrially encoded ETC subunits (*MT-ND, MT-CYB, MT-CO, MT-ATP*), showing widespread upregulation across 8/9 populations. **(b)** Annotated log□ fold-change heatmap of the six deleted 22q11.2 mitochondrial genes across cell types (*SLC25A1, MRPL40*, and *TXNRD2* significantly reduced across multiple neural populations). **(c)** Stacked counts of significantly upregulated (coral) versus downregulated (navy) nuclear-encoded ETC Complex I–V subunits per cell type (∼5:1 upregulation bias). **(d)** Divergent GSEA Normalized Enrichment Scores (NES) across IPC, EN-fetal-early, IN-fetal, and Oligodendrocytes showing concurrent activation of mitochondrial/OXPHOS pathways and suppression of synaptic signaling programs. **(e)** Cell-type log□ fold-change profile of key mitochondrial fusion/fission (*OPA1, MFN2, DNM1L*), biogenesis (*GABPA, TFAM, PPARGC1A*), and antioxidant defense (*CAT, SOD2, GPX4*) regulators. **(f)** Proposed mechanistic cascade linking 22q11.2 mitochondrial gene haploinsufficiency to compensatory ETC stress, impaired dynamics/ROS defense, synaptic suppression, and neuropsychiatric risk convergence.

Consistent with this compensatory bioenergetic state, GSEA confirmed simultaneous activation of mitochondrial respiratory chain and oxidative phosphorylation gene sets alongside suppression of synaptic transmission and postsynaptic signaling pathways in IPC, EN-fetal-early, IN-fetal, and oligodendrocytes (Figure 7d). At the same time, key nuclear regulators of mitochondrial quality control, biogenesis, and reactive oxygen species (ROS) detoxification were impaired: *OPA1* (inner membrane fusion) was significantly downregulated in five cell types, *GABPA*/NRF2 (mitochondrial biogenesis) in four, and *CAT* (catalase antioxidant defense) in four (Figure 7e). Together, these primary fetal observations support a mechanistic cascade in which 22q11.2 haploinsufficiency triggers mitochondrial bioenergetic and redox stress, compensatory ETC transcriptional upregulation, impaired organelle dynamics and antioxidant capacity, ultimately suppressing ATP-intensive neuronal maturation and synaptic programs (Figure 7f).

## Discussion

We present a single-cell transcriptomic resource of the developing human fetal cortex at 15w6d PCW in 22q11.2DS and use it to chart cell-type composition, the cell-type-resolved footprint of the deletion, dysregulated pathways, altered developmental trajectories, and convergence with neuropsychiatric disease genes. As an analytical resource derived from primary human fetal tissue, the dataset complements engineered model-system studies and provides an open reference for the research community investigating 22q11.2DS neurodevelopment and other neuropsychiatric conditions.

Three core observations frame our convergent mechanistic hypothesis. First, the deletion’s transcriptional impact is highly cell-type-specific rather than uniform, with developing excitatory and inhibitory neuronal lineages mounting far larger *trans*-regulatory responses than non-neural populations. Second, although mitochondrial 22q11.2 locus genes (notably *SLC25A1*, *MRPL40*, and *TXNRD2*) undergo expected hemizygous reduction, the broader cellular response is characterized by compensatory upregulation of mitochondrial- and nuclear-encoded ETC transcripts accompanied by impaired mitochondrial fusion (*OPA1*), biogenesis (*GABPA*/NRF2□), and antioxidant defense (*CAT*), coinciding with suppression of synaptic programs. Third, fetal 22q11.2DS DEGs converge most strongly on curated schizophrenia risk genes already at mid-gestation.

### Mitochondrial dysfunction as a convergent early mechanism

The 22q11.2 locus encodes six mitochondrial proteins, *MRPL40, PRODH, SLC25A1, TANGO2, TXNRD2*, and *ZDHHC8*, spanning mitochondrial translation, proline and citrate metabolism, redox defense, and protein palmitoylation. In our data, *SLC25A1, MRPL40, TXNRD2*, and *ZDHHC8* are significantly reduced across multiple neural cell types; rather than a simple uniform loss of oxidative phosphorylation transcripts, this primary dosage deficit is accompanied by compensatory upregulation of mtDNA- and nuclear-encoded ETC subunits (including Complex IV), positive GSEA enrichment of OXPHOS/ribosomal gene sets, and downregulation of *OPA1*, *GABPA*, and *CAT* (Figure 7). This primary-tissue signature aligns closely with our companion findings in patient-derived 22q11.2DS subpallial organoids and forebrain assembloids, where 22q11.2DS interneurons exhibit excessive mitochondrial fragmentation, reduced functional oxidative phosphorylation, a glycolytic shift, and disrupted calcium signaling, phenotypes that were also observed functionally in primary developing human cortical tissue in that study^16^. The concordance between primary human fetal cortex and patient-derived organoid/assembloid models indicates that mitochondrial and metabolic vulnerability is a reproducible, intrinsic early feature of the 22q11.2DS neural phenotype.

These findings sit within a broader literature linking 22q11.2 haploinsufficiency to bioenergetic impairment: iPSC-derived neurons from individuals with 22q11.2DS and schizophrenia exhibit reduced ATP synthesis and diminished Complex I/IV activity^17^; reduced dosage of the redox gene *TXNRD2* drives reactive oxygen species accumulation, cortical under-connectivity, and cognitive deficits reversible by antioxidants in mouse models^18^; and pharmacological enhancement of mitochondrial function rescues blood–brain-barrier and behavioral phenotypes in 22q11.2DS models^19^. We therefore propose that cell-type-specific mitochondrial and metabolic stress starts during fetal corticogenesis and biases neuronal maturation and circuit assembly, predisposing the 22q11.2DS brain to later neuropsychiatric illness and nominating bioenergetic/redox pathways as tractable therapeutic targets.

### Altered maturation tempo and disease convergence

Our pseudotime and RNA-velocity analyses indicate a perturbed maturation distribution along the dorsal excitatory-neuron trajectory, echoing cortical organoid studies reporting aberrant neurodevelopmental timing in 22q11.2DS-associated schizophrenia^11^. Combined with significant fetal-stage convergence of 22q11.2DS DEGs onto risk genes for schizophrenia, major depressive disorder, and bipolar disorder, these results support a neurodevelopmental-origins framework in which psychiatric risk pathways are engaged months to decades before clinical onset. Because neurogenesis, neurite outgrowth, and synaptogenesis impose steep bioenergetic demands, early mitochondrial stress offers a mechanistic bridge linking the primary microdeletion to altered neuronal maturation and synaptic vulnerability.

## Limitations

This resource is derived from a single 22q11.2DS–control human fetal donor pair at 15w6d PCW; although gestational age (15w6d PCW), scRNA-seq-inferred biological sex (both male, XY), and same-day parallel tissue processing were matched between donors, donor genetic ancestry was unavailable due to de-identification and anatomical cortical subregions were not finely sub-dissected, so future biological replication (upon tissue availability) across independent donors and developmental stages should be a priority in the field. Trajectory inferences (Slingshot pseudotime, Monocle3 spatial autocorrelation, and scVelo RNA velocity) are computational reconstructions from a single gestational snapshot rather than longitudinal lineage tracing, and genotype shifts along pseudotime should be interpreted accordingly. This study is presented as an analytical single-cell resource without new wet-lab perturbation experiments, so mechanistic cascades represent testable hypotheses grounded in our companion organoid/assembloid functional studies^16^. Finally, short-term (24 h) *ex vivo* slice culture itself accelerates progenitor-to-neuron differentiation, a factor that should be accounted for when analyzing the 24 h libraries.

## Methods

### Human fetal cortical tissue procurement and ex vivo slice culture

Human fetal cerebral cortical tissue from an individual with a 22q11.2 deletion (confirmed clinically by prenatal chorionic villus sampling [CVS], with chromosome 22q11.2 LCR22A–D haploinsufficiency independently verified by regional scRNA-seq dosage profiling) and a gestational-age-matched euploid control at 15w6d PCW was obtained with informed consent under a protocol approved by the Research Compliance Office at Stanford University. Both tissues were collected on the same day within a 1 h interval and processed together in parallel for all downstream procedures within 4 h of collection. Donor genetic ancestry was unavailable due to de-identification; donor biological sex was inferred directly from scRNA-seq expression as male (XY) for both donors based on robust expression of Y-chromosome genes (*RPS4Y1*, *USP9Y*, *UTY*, *NLGN4Y*, and *DDX3Y*) and absence of *XIST* across all four libraries. For *ex vivo* slice culture, dissected cortical regions were transferred onto porous cell-culture membrane inserts (Falcon, 353090) and maintained for 24 h in slice culture medium (66% Basal Medium Eagle [BME], 25% Hanks’ Balanced Salt Solution [HBSS], 5% fetal bovine serum [FBS], 1% N-2 supplement, 1% antibiotic–antimycotic, and L-glutamine; Invitrogen) supplemented with 0.66% D-(+)-glucose (Sigma) in a humidified incubator at 37 °C and 5% CO□ ^8,16^.

### Single-cell dissociation, library preparation, and sequencing

Cortical tissue was enzymatically dissociated to a single-cell suspension using Accutase (Innovative Cell Technologies) and profiled both acutely (0 h) and after 24 h of *ex vivo* slice culture using droplet-based 3’ scRNA-seq (10x Genomics) ^20^. Dissociated cells were washed and resuspended in cold filter-sterilized PBS containing 0.02% bovine serum albumin (BSA), quantified for viability and concentration, and loaded onto a Chromium Single Cell 3’ chip (targeting ∼10,000–18,000 recovered cells per channel) to generate gel beads-in-emulsion (GEMs). Libraries were constructed using the Chromium Single Cell 3’ GEM, Library & Gel Bead Kit v2 (10x Genomics) according to the manufacturer’s protocol, pooled, and sequenced on an Illumina NovaSeq 6000 (S4 flow cell). Per-library Cell Ranger quality-control metrics are summarized in Table 2 and **Figure S1c,d**.

### Quality control, multi-sample integration, clustering, and cell-type annotation

Raw sequencing FASTQ files were aligned to the human reference genome (GRCh38) and quantified using Cell Ranger v7.2.0 (10x Genomics). Downstream single-cell processing was performed in R (v4.3) using Seurat v5 ^21^. Low-quality droplets were excluded if they exhibited >10% mitochondrial UMI content, <200 detected genes, or an abnormally high gene count exceeding the library median plus 3 median absolute deviations (MAD). Putative multiplet droplets were identified per library using DoubletFinder ^22^ and removed, yielding 52,548 high-quality singlets across the four libraries. Per-sample normalization and variance stabilization were carried out with SCTransform ^23^, followed by principal component analysis (PCA). Cross-sample batch integration was performed using Seurat v5 IntegrateLayers (CCAIntegration and Harmony-verified embeddings ^24^, normalization.method = "SCT") to construct a shared nearest-neighbor graph, unsupervised Louvain clusters, and 2D UMAP coordinates ^25^. Cluster marker genes were identified via FindAllMarkers (Wilcoxon rank-sum test, minimum detection fraction 10%). Cell-type identities were assigned using SingleR ^26^ against a published developing human brain single-cell reference atlas ^27^ and curated manually against canonical lineage markers into nine populations: RG, IPC, EN-fetal-early, EN-fetal-late, IN-fetal, Oligodendrocytes (OPC/Oligo), Pericytes, Microglia, and Endothelial cells.

### Differential gene expression and chromosome 22q11.2 locus dosage analysis

Cell-type-resolved differential expression comparing 22q11.2DS versus Control was evaluated within each of the nine annotated populations using Seurat’s two-sided Wilcoxon rank-sum test with Benjamini–Hochberg false discovery rate (FDR) adjustment ^28^ across all tested genes. For cell-type whole-transcriptome analyses (Figure 3), genes with FDR < 0.05 and |log□ FC| > 0.25 were classified as differentially expressed. Unannotated Ensembl clone identifiers (e.g., AC0*/AL0*) were cross-referenced to official HUGO Gene Nomenclature Committee (HGNC) symbols ^29^ via Ensembl BioMart GRCh38 coordinates ^30^ where protein-coding mappings existed. Chromosome 22q11.2 regional dosage profiles (Figure 1e; Figure 4a,b; **Figure S1b**) were ordered by GRCh38 transcriptional start site across the deleted LCR22A–D interval (36 expressed locus genes, highlighting the six mitochondrial genes *MRPL40*, *PRODH*, *SLC25A1*, *TANGO2*, *TXNRD2*, and *ZDHHC8*) alongside immediately flanking disomic chromosome 22 genes.

### Gene-set enrichment, developmental trajectory, and DisGeNET disease-convergence analyses

For each cell type, all expressed genes were ranked in descending order of average log□ fold change (22q11.2DS vs. Control) and subjected to Gene Set Enrichment Analysis (GSEA) ^31^ using clusterProfiler^32^. Gene Ontology (GO) ^33^, Cellular Component (CC), Molecular Function (MF), and Biological Process (BP) analyses were run via gseGO against org.Hs.eg.db (v3.18.0), and KEGG pathway enrichment ^34^ was run via gseKEGG following symbol-to-Entrez conversion with bitr (Benjamini–Hochberg *P*_adj < 0.05 for cross-cell-type synthesis in Figure 4c and Figure 7d; top activated and suppressed gene sets per ontology shown in **Figures S2–S10**).

Developmental pseudotime trajectories across neural populations were inferred using Slingshot ^35^ principal curves anchored on radial glia (RG) in the integrated UMAP manifold (Figure 5a,b), complemented by trajectory-associated gene discovery using Monocle3 ^36^ spatial autocorrelation (Moran’s *I*; Figure 5e). Spliced and unspliced mRNA count matrices were quantified from Cell Ranger BAM alignments using velocyto ^37^ and modeled with scVelo ^38^ to project RNA-velocity stream fields onto the unified UMAP embedding (Figure 5c). Genotype pseudotime distributions along the excitatory lineage (*n* = 43,842 cells across RG, IPC, EN-fetal-early, and EN-fetal-late) were compared via two-sample Kolmogorov–Smirnov testing (Figure 5d).

Disease-gene convergence (Table 1; Figure 6) was evaluated against curated human disorder gene sets from DisGeNET ^39^ for schizophrenia (*n* = 995 genes), major depressive disorder (*n* = 238), bipolar disorder (*n* = 489), Alzheimer’s disease (*n* = 209), intellectual disability (*n* = 1,143), and autism spectrum disorder (*n* = 543). Global 22q11.2DS DEGs (*n* = 784 genes meeting |log□ FC| > 1.0 and FDR < 0.05 across all cells) were tested for overlap with each DisGeNET set via two-sided Fisher’s exact testing (Table 1; Figure 6a–c), and cell-type-specific enrichment was quantified across all nine populations using two-sided Fisher’s exact Odds Ratios with Benjamini–Hochberg correction (Figure 6d).

## Supporting information

Supplementary Data_DEGs by Cell Type

## Data and code availability

Raw sequencing reads and processed Seurat/scanpy single-cell count matrices are being deposited in the NCBI Gene Expression Omnibus (GEO). Extracted source-data tables and reproducible R and Python figure-generation scripts used to build all main and supplementary figures in this resource are organized in the project repository (https://github.com/dhritinagar7/22q11DS-fetal-cortex-scRNAseq).

## Acknowledgments

We thank the members of the Brain Therapeutics Laboratory at Stanford University for helpful discussions and critical reading of the manuscript, and we thank the donors and the Department of Obstetrics and Gynecology at Stanford Hospital for providing access to human fetal cortical tissue. This work was supported by a Uytengsu-Hamilton 22q11 Neuropsychiatry Research Award (Maternal and Child Health Research Institute, Stanford University) and a Dunlevie Maternal-Fetal Medicine Center Research Seed Grant (Stanford University), both awarded to A.M.H. D.N. was supported by a postdoctoral fellowship from the Stanford Maternal and Child Health Research Institute (MCHRI), and A.M.H. was further supported by the McCormick & Gabilan Faculty Award at Stanford University. Z.G. is supported by City of Hope Start-Up funds.

## Declarations

### Author contributions

D.N. and A.M.H. conceptualized the study. D.N. and L.L. collected the human fetal cortical tissue. D.N. processed and cultured the tissue *ex vivo* and prepared the single-cell suspensions and sequencing libraries. D.N., Z.G. and Z.H. analyzed the sequencing data. D.N. and A.M.H. wrote the manuscript, and L.L., Z.G., and Z.H. reviewed and revised it.

---

**Figure S1.**
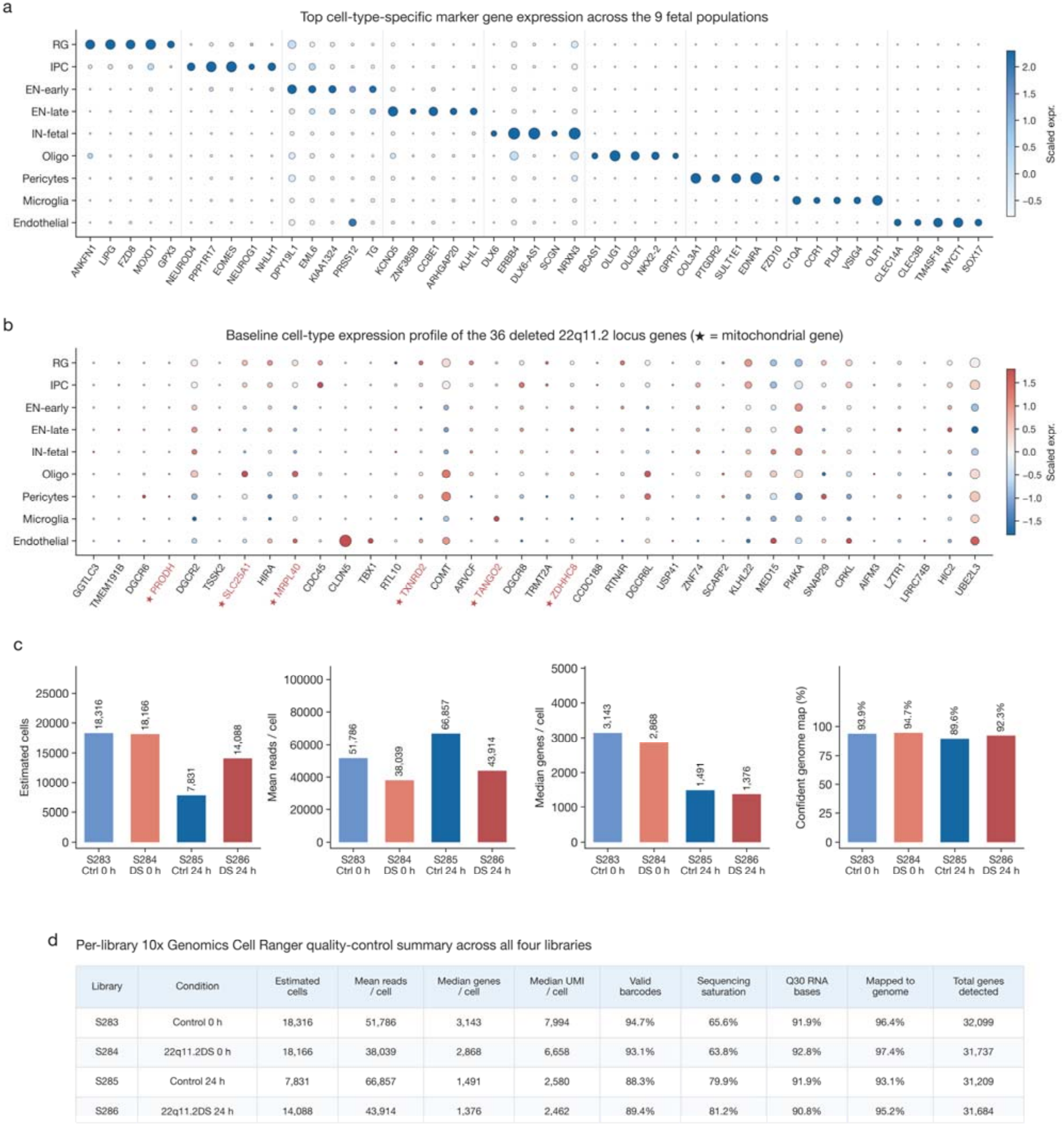
Comprehensive single-cell quality control and baseline marker / 22q11.2 locus dot-plot reference. **(a)** Dot plot of the top five protein-coding marker genes per cluster across all nine annotated fetal brain populations (45 markers total). **(b)** Baseline cell-type expression profile of all 36 expressed genes within the deleted chromosome 22q11.2 LCR22A–D interval ordered by genomic position ( denotes the six mitochondrial locus genes). **(c)** Bar charts comparing estimated cell recovery, mean reads per cell, median genes per cell, and confident genome mapping rates across the four 10x Chromium libraries (S283 Control 0 h, S284 22q11.2DS 0 h, S285 Control 24 h, S286 22q11.2DS 24 h). **(d)** Complete 11-metric Cell Ranger v7.2.0 quality-control summary table.

**Figure S2.**
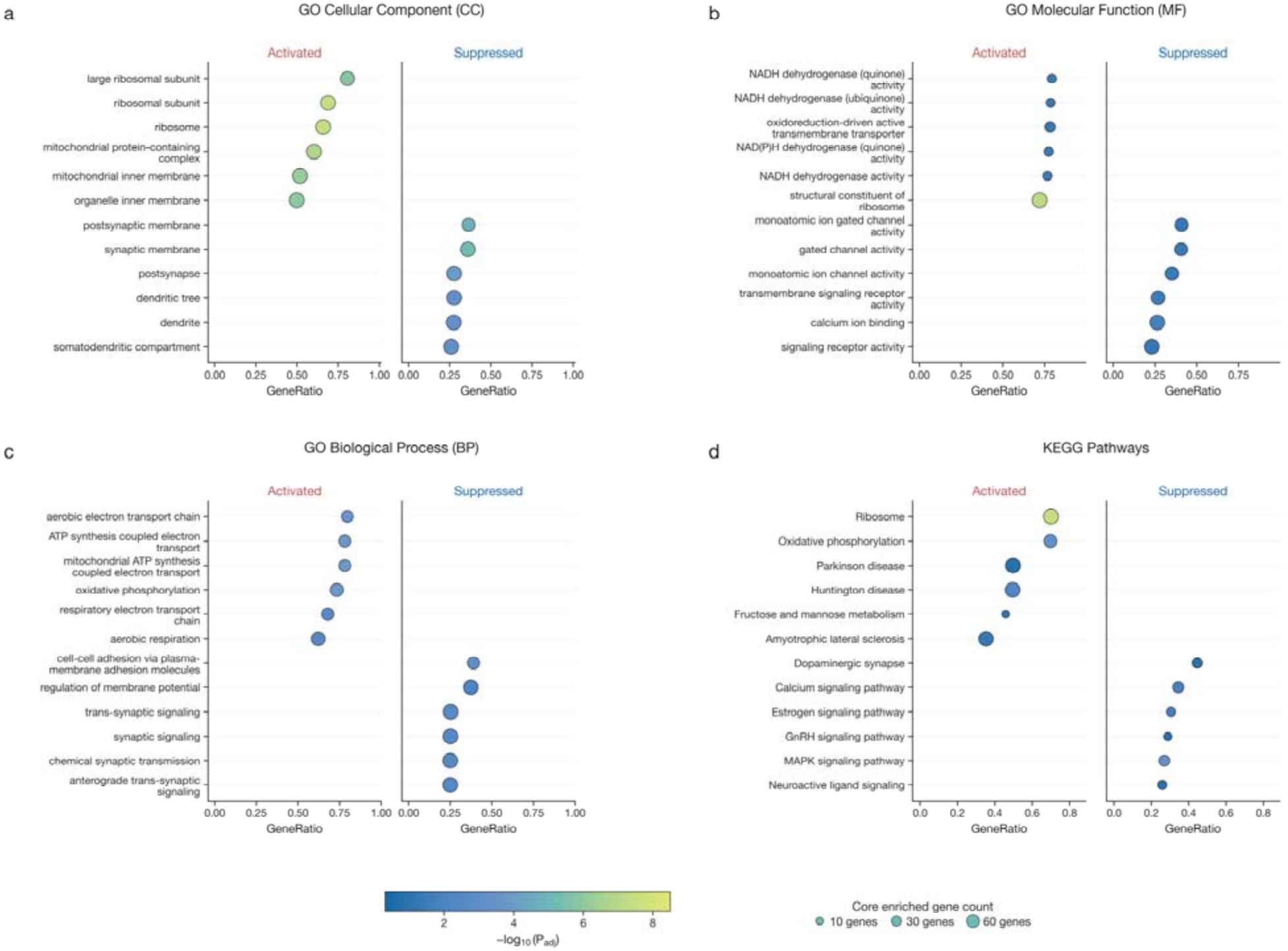
Cell-type-resolved gene-set enrichment analysis: early fetal excitatory neurons (EN-fetal-early). Split GSEA dot plots showing top activated versus suppressed gene sets in 22q11.2DS versus Control across **(a**) GO Cellular Component (CC), **(b)** GO Molecular Function (MF), **(c)** GO Biological Process (BP), and **(d)** KEGG Pathways (dot size encodes core enriched gene count; color encodes −log□□(*P*_adj)).

**Figure S3.**
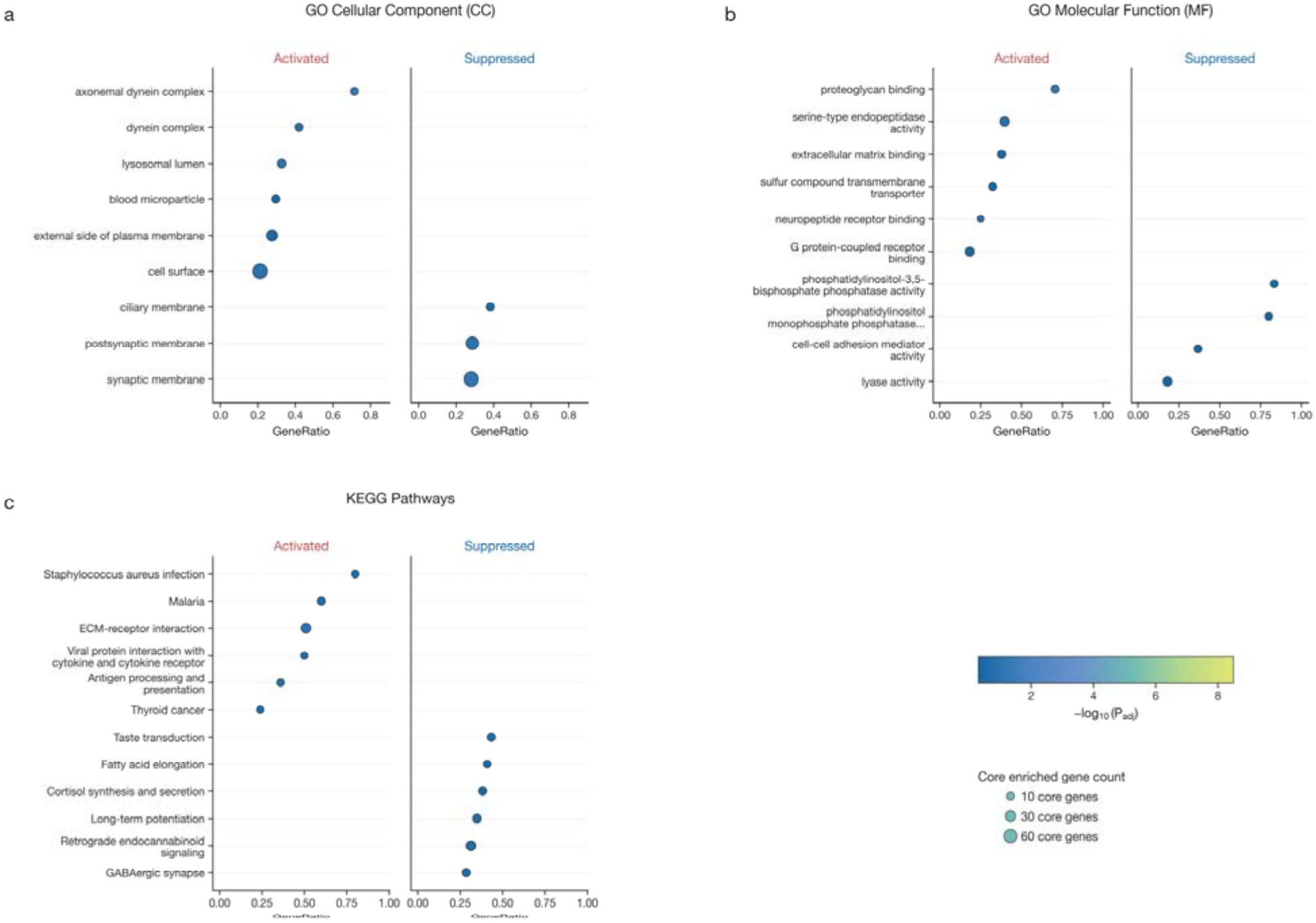
Cell-type-resolved GSEA: late fetal excitatory neurons (EN-fetal-late). Split GSEA dot plots (Activated vs. Suppressed, 22q11.2DS vs. Control) across **(a)** GO CC, **(b)** GO MF, and **(c)** KEGG Pathways.

**Figure S4.**
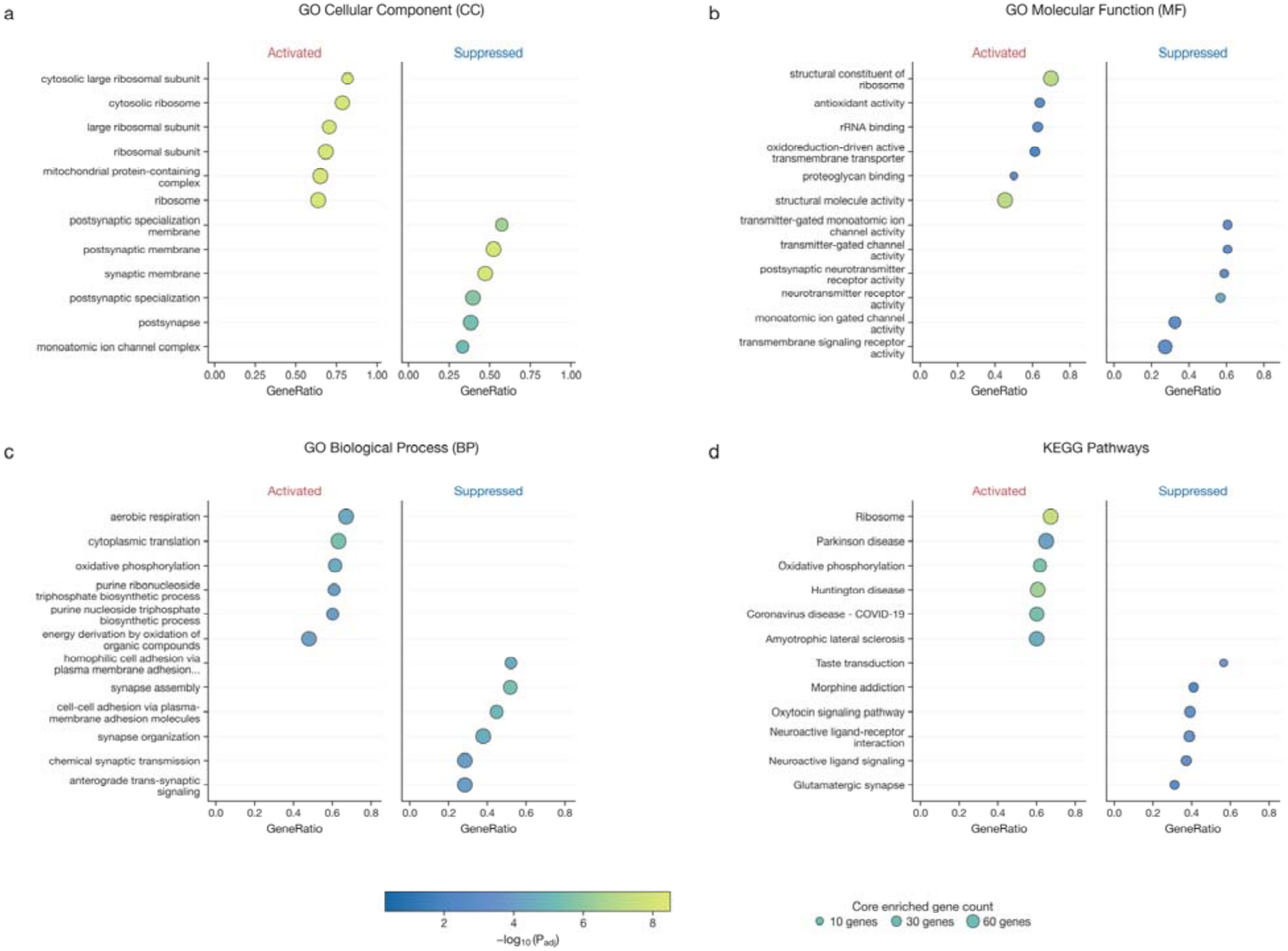
Cell-type-resolved GSEA: fetal inhibitory interneurons (IN-fetal). Split GSEA dot plots (Activated vs. Suppressed, 22q11.2DS vs. Control) across **(a)** GO CC, **(b)** GO MF, **(c)** GO BP, and **(d)** KEGG Pathways.

**Figure S5.**
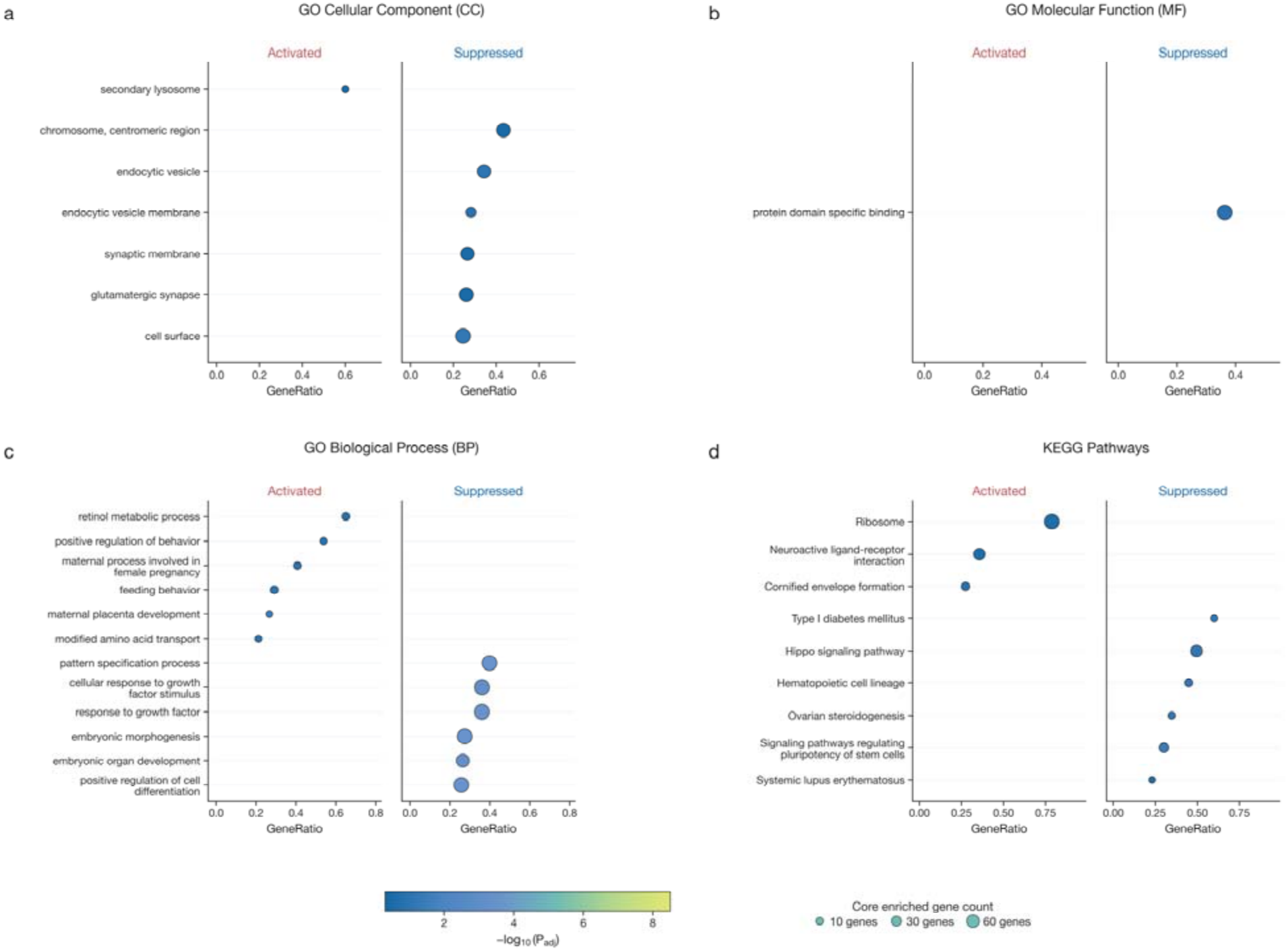
Cell-type-resolved GSEA: radial glia progenitors (RG). Split GSEA dot plots (Activated vs. Suppressed, 22q11.2DS vs. Control) across **(a)** GO CC, **(b)** GO MF, **(c)** GO BP, and **(d)** KEGG Pathways.

**Figure S6.**
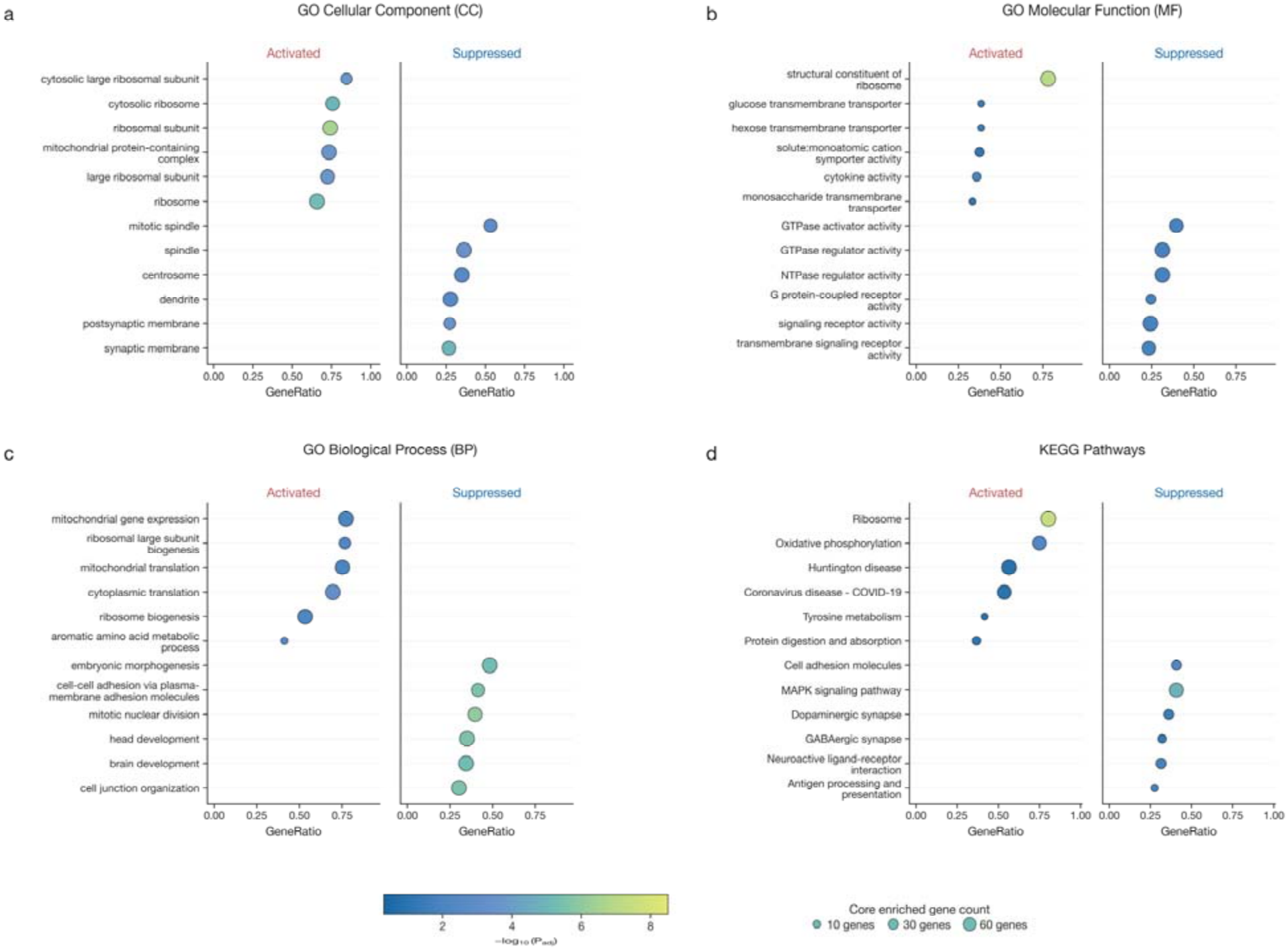
Cell-type-resolved GSEA: intermediate progenitor cells (IPC). Split GSEA dot plots (Activated vs. Suppressed, 22q11.2DS vs. Control) across **(a)** GO CC, **(b)** GO MF, **(c)** GO BP, and **(d)** KEGG Pathways.

**Figure S7.**
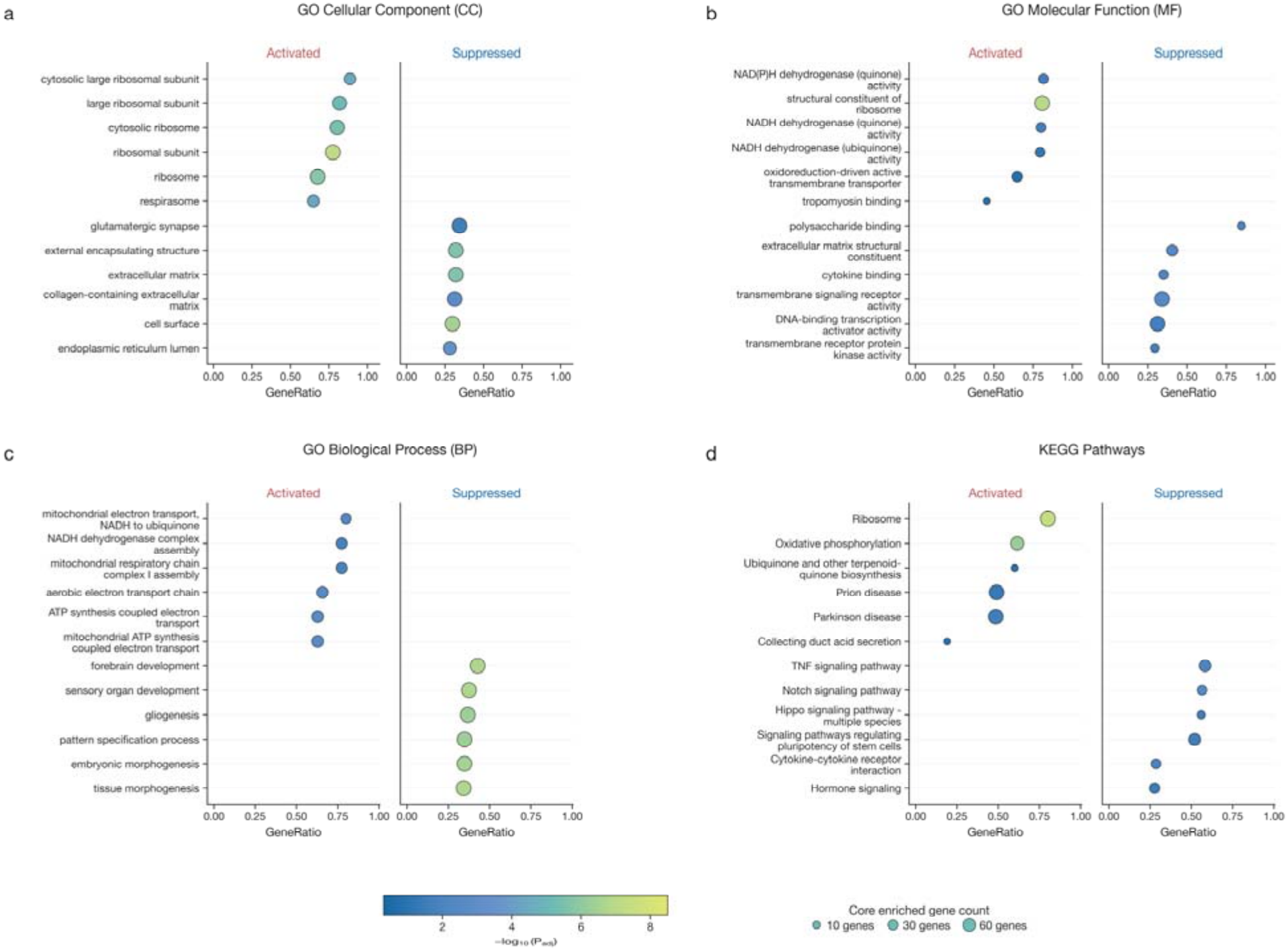
Cell-type-resolved GSEA: oligodendrocyte-lineage cells (OPC / Oligo). Split GSEA dot plots (Activated vs. Suppressed, 22q11.2DS vs. Control) across **(a)** GO CC, **(b)** GO MF, **(c)** GO BP, and **(d)** KEGG Pathways.

**Figure S8.**
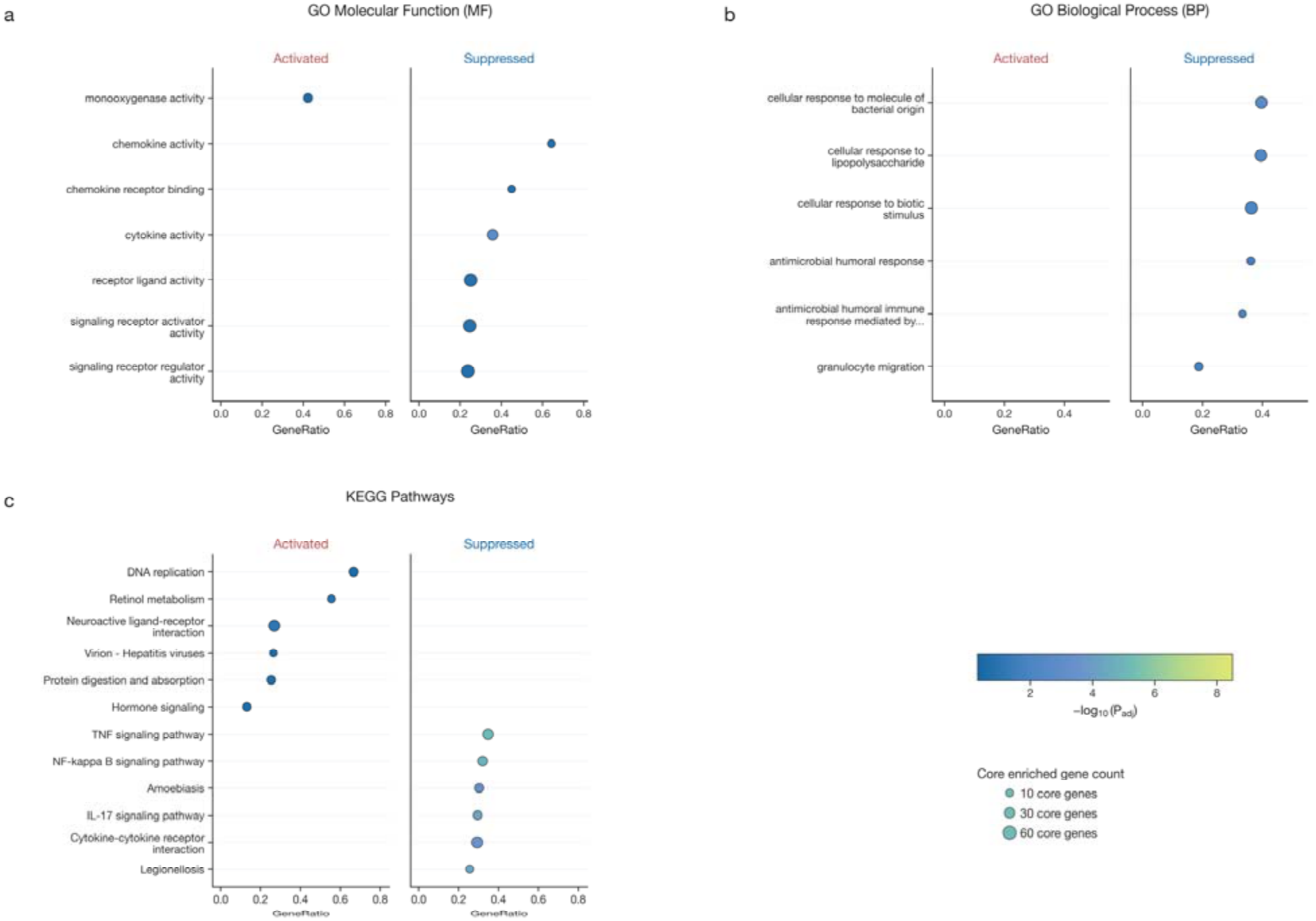
Cell-type-resolved GSEA: cerebrovascular pericytes. Split GSEA dot plots (Activated vs. Suppressed, 22q11.2DS vs. Control) across **(a)** GO MF, **(b)** GO BP, and **(c)** KEGG Pathways.

**Figure S9.**
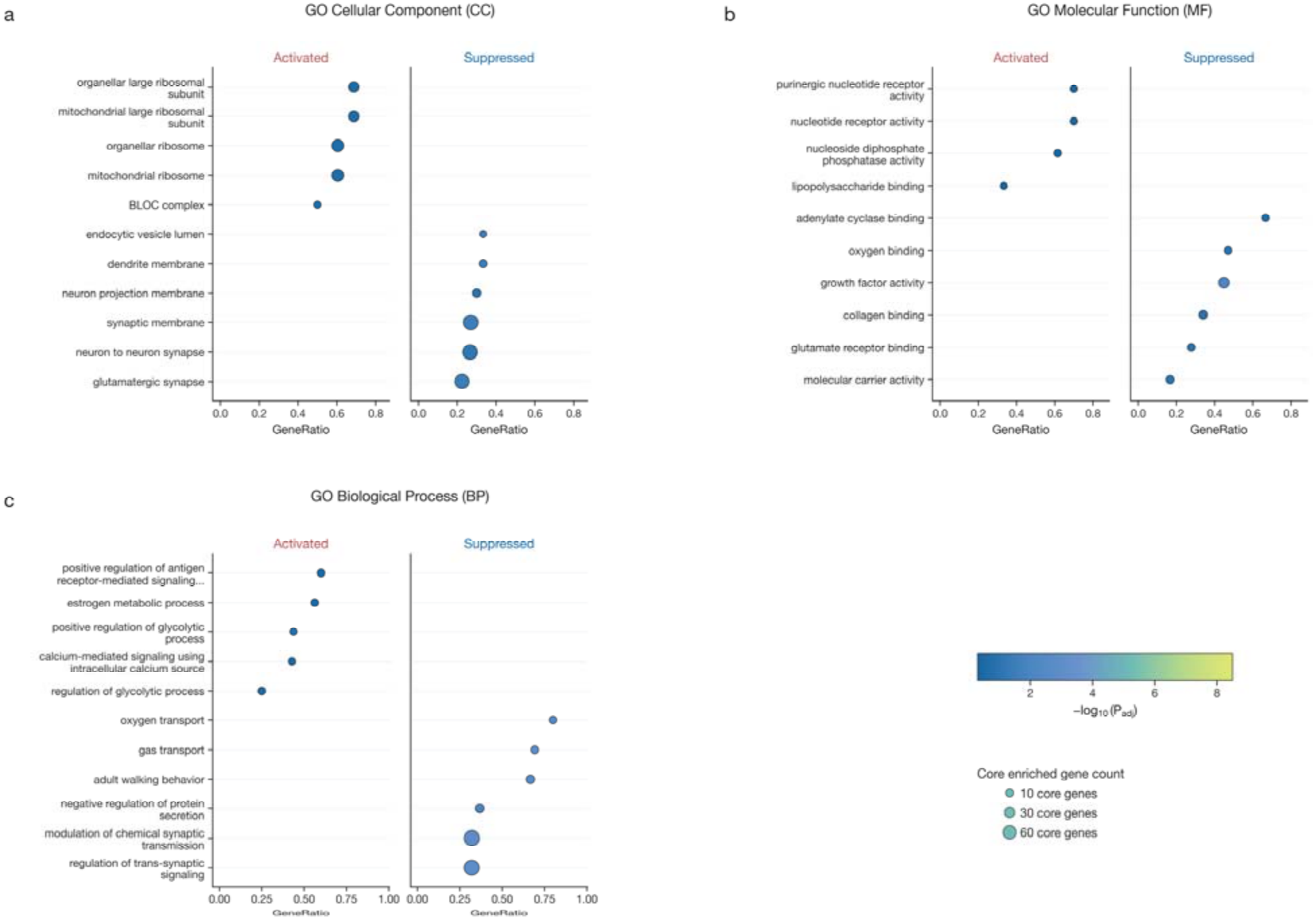
Cell-type-resolved GSEA: cerebrovascular endothelial cells. Split GSEA dot plots (Activated vs. Suppressed, 22q11.2DS vs. Control) across **(a)** GO CC, **(b)** GO MF, and **(c)** GO BP.

**Figure S10.**
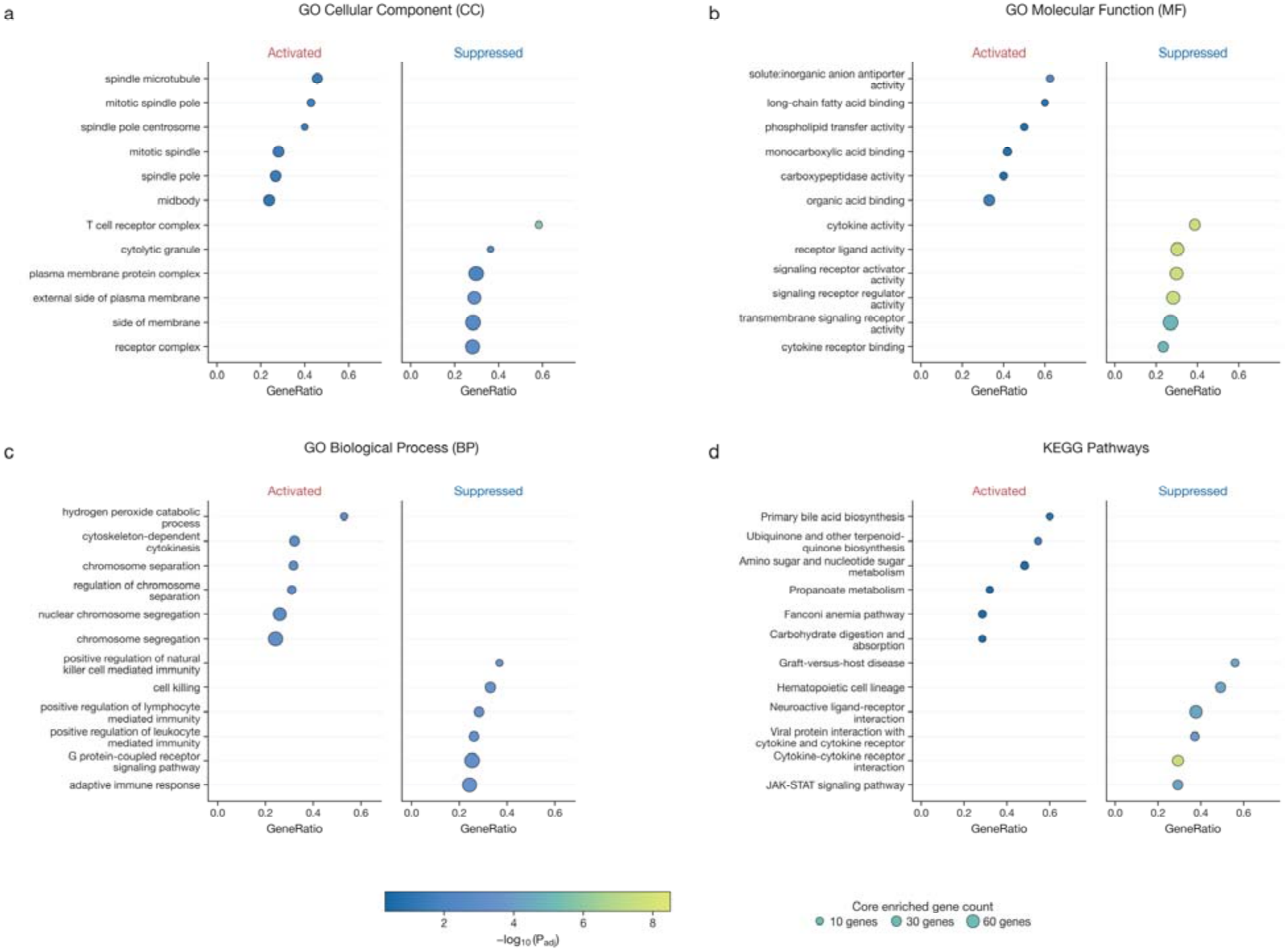
Cell-type-resolved GSEA: fetal brain microglia. Split GSEA dot plots (Activated vs. Suppressed, 22q11.2DS vs. Control) across **(a)** GO CC, **(b)** GO MF, **(c)** GO BP, and **(d)** KEGG Pathways.

